# Interpretable Machine Learning-Assisted Analysis of Spatial and Temporal Drug Responses in a Multilayer Paper-Supported 3D Tumor Model

**DOI:** 10.64898/2026.11.27.769630

**Authors:** Ankit Kumar, Bhushan J. Toley

**Affiliations:** Department of Chemical Engineering Indian Institute of Science Bangalore, India; Department of Bioengineering Indian Institute of Science Bengaluru, Karnataka 560012 India

**Keywords:** Paper-based 3D culture, drug combination, Bliss independence, spatial heterogeneity, SHAP, XGBoost

## Abstract

Tumor drug response varies with position because transport of drugs, oxygen and nutrients is limited in solid tissue, yet most 3D models report a single averaged viability. We used a multilayer paper-supported 3D culture of MDA-MB-231 breast cancer cells, in which eight stacked layers (L1–L8, about 1.6 mm in total) can be separated and analysed individually, to measure concentration-, time- and depth-dependent responses to doxorubicin (DOX), paclitaxel (PTX) and their combination. Viability varied non-monotonically with depth: intermediate layers (L4–L6) frequently retained more viable cells than the outer layers, for example 14.2% (L8) to 69.3% (L6) at 1 µM DOX. Bliss independence analysis, with Monte Carlo propagation of replicate variability, showed that the combination acted close to additivity, with excess over independence between about −4.85 and +5.24 percentage points. The excess was most consistently positive at 1 µM DOX + 10 nM PTX (largest in L3–L6), changed sign with depth at 2.5 µM + 25 nM, and was negative at saturating doses. Seven regression models were compared by grouped nested cross-validation, and XGBoost performed best (validation R² = 0.936 ± 0.015; RMSE 7.06 ± 0.96 percentage points). Partial dependence and SHAP analyses recovered the non-monotonic layer effect. Out-of-fold DOX–PTX SHAP interaction values correlated with Bliss excess across concentrations (Pearson r = 0.736; Spearman ρ = 0.748) but not significantly across time. Layer-resolved analysis therefore exposes depth-dependent drug interactions that averaged viability hides, and interpretable machine learning can summarise such data, with the model–experiment correspondence best treated as a consistency check.

## Introduction

The tumor microenvironment plays a critical role in cancer progression and therapeutic response by creating spatially heterogeneous conditions within solid tumors. Limited transport of oxygen, nutrients, metabolites, and therapeutic agents, together with abnormal vascularization, produces nonuniform biochemical and physiological conditions across tumor regions ^1–3^. Consequently, cancer cells residing at different spatial locations may exhibit distinct metabolic activities, proliferative states, and sensitivities to anticancer treatments^4,5^. Consequently, cancer cells residing at different spatial locations may exhibit distinct metabolic activities, proliferative states, and sensitivities to anticancer treatments. Such heterogeneity contributes to variable therapeutic responses and represents an important challenge in the development and evaluation of effective cancer treatments. Experimental models capable of resolving drug responses across spatially distinct tumor regions are therefore essential for understanding treatment heterogeneity and improving preclinical drug screening^6–9^.

Conventional two-dimensional (2D) cell culture systems are widely employed for evaluating anticancer drugs because of their simplicity, reproducibility, and experimental accessibility. However, these systems do not adequately reproduce the three-dimensional (3D) cellular organization and transport limitations characteristic of solid tumors^10–12^. Three-dimensional culture models, including tumor spheroids, organoids, and scaffold-supported systems, offer improved representations of tissue architecture and cell–microenvironment interactions^13–15^. Nevertheless, quantitative investigation of spatially heterogeneous drug responses remains challenging in many 3D models, particularly when cells from different tissue depths cannot be independently accessed and analyzed. This limitation becomes especially important when evaluating combination treatments, for which therapeutic interactions may vary across spatially distinct cellular populations.

Paper-supported 3D cell culture systems provide an experimentally accessible approach for investigating spatial heterogeneity in engineered tumor tissues. In these platforms, cancer cells embedded within an extracellular matrix are supported by porous paper scaffolds that can be assembled into multilayer constructs^15,16^. The stacked architecture enables the formation of transport-limited microenvironments while allowing individual layers to be separated for subsequent analysis. Unlike conventional 3D models that primarily provide bulk measurements, multilayer paper-supported cultures facilitate direct assessment of cellular responses at defined positions within the construct^17–19^. This feature makes them particularly suitable for investigating depth-dependent drug sensitivity and the spatial distribution of treatment effects. In our previous work, we developed a wax-printing-free paper-supported 3D culture platform using a simple 3D-printed press-fit enclosure, demonstrating its ability to support multilayer tumor cultures and resolve spatial variations in cellular viability following anticancer drug treatment^20^.

Drug combinations are frequently investigated to improve anticancer treatment efficacy, but a greater reduction in cell viability under combination treatment does not necessarily indicate pharmacological synergy. The interaction between two drugs depends on whether their observed combined effect exceeds, matches, or falls below the response expected from their individual activities. Quantitative reference models, such as Bliss independence, provide a framework for distinguishing synergistic, additive, and antagonistic interactions. Although combination drug responses have been examined in various 3D culture systems, the spatial and temporal variation of these interactions within multilayer paper-supported tumor models remains insufficiently characterized. In particular, evaluating drug interactions independently across tissue depth may reveal response patterns that are obscured when treatment efficacy is assessed using a single averaged viability measurement.

The simultaneous influence of drug concentration, treatment duration, and spatial position also introduces nonlinear relationships that can be difficult to characterize using conventional statistical approaches alone. Machine-learning methods provide opportunities to analyze such multidimensional experimental datasets and predict cellular responses under different treatment conditions. Ensemble learning algorithms, including random forest, gradient boosting, XGBoost, and CatBoost, can capture complex relationships between experimental variables and measured outcomes. However, predictive accuracy alone offers limited insight into how individual variables and their interactions contribute to the observed responses. Interpretable machine-learning approaches, including partial dependence analysis and SHapley Additive exPlanations (SHAP), can help address this limitation by identifying influential variables, characterizing nonlinear response patterns, and quantifying feature-interaction

Although paper-supported three-dimensional (3D) tumor models have been widely investigated for cancer cell culture and drug-response assessment, the integrated characterization of spatially and temporally heterogeneous drug interactions remains comparatively unexplored. Previous studies have demonstrated layer-resolved drug responses, concentration-dependent cytotoxicity, and combination treatments; however, the integration of spatially resolved Bliss interaction analysis with interpretable machine learning in stacked paper-supported tumor models has received limited attention. In particular, the relationship between experimentally quantified drug interactions and machine-learning-derived interaction contributions remains insufficiently characterized. Addressing this gap, the present study investigates concentration-, time-, and layer-dependent responses to doxorubicin and paclitaxel, individually and in combination, using a multilayer paper-supported 3D tumor model. Bliss independence analysis is employed to quantify spatial and temporal variations in drug interactions, while interpretable machine learning is used to characterize nonlinear response patterns and evaluate the correspondence between model-derived interaction effects and experimentally determined Bliss excess. This integrated approach provides a framework for investigating heterogeneous chemotherapy responses within spatially organized 3D tumor cultures.

In the present study, we investigate the concentration-, time-, and layer-dependent responses of MDA-MB-231 breast cancer cells to doxorubicin (DOX) and paclitaxel (PTX), administered individually and in combination, using a multilayer paper-supported 3D tumor model. Spatially resolved cell viability measurements are used to characterize therapeutic responses across eight independently accessible layers. Bliss independence analysis is employed to quantify concentration- and time-dependent variations in drug interactions, together with uncertainty-based assessment of the probability of synergy. Seven regression algorithms are evaluated using grouped nested cross-validation to predict cell viability from drug concentrations, treatment duration, and layer position. The selected XGBoost model is subsequently interpreted using partial dependence and SHAP analyses to investigate nonlinear feature effects and interactions. Finally, out-of-fold model-derived DOX–PTX interaction contributions are compared with experimentally determined Bliss excess scores to assess the correspondence between computationally identified interactions and observed drug-response behavior. Through this integrated experimental and computational framework, the study aims to provide a spatially resolved understanding of combination-drug responses in multilayer 3D tumor cultures.

## Materials & Methods

### Materials

Dulbecco’s Modified Eagle Medium/Nutrient Mixture F-12 Ham (DMEM/F-12, 1:1 mixture; Cat. No. D8437-500ML), phosphate-buffered saline (PBS, pH 7.4; Cat. No. P4474-500ML), doxorubicin hydrochloride (≥98%, HPLC; Cat. No. D1515-10MG), paclitaxel isolated from *Taxus brevifolia* (≥95%, HPLC; Product Code T7402), and propidium iodide (≥94%, HPLC; Cat. No. P4170-10MG) were purchased from Sigma-Aldrich (St. Louis, MO, USA). Calcein acetoxymethyl ester (Calcein AM; Cat. No. C1430) was obtained from Invitrogen (Thermo Fisher Scientific, Eugene, OR, USA). Fetal bovine serum (FBS, qualified) was purchased from Gibco (Thermo Fisher Scientific, USA). Antibiotic-antimycotic solution (100×, containing penicillin, streptomycin, and amphotericin B) was obtained from Himedia Laboratories (Mumbai, India). Matrigel® Basement Membrane Matrix was purchased from Corning (Corning, NY, USA).

Whatman Grade 1 qualitative filter paper (Cat. No. 1001-125, diameter 125 mm; Cytiva, Marlborough, MA, USA) was used as the scaffold material for multilayer cell culture fabrication. The cellulose-based filter paper possesses a nominal thickness of approximately 180 μm and an average pore size of approximately 11 μm, enabling cell attachment and transport of oxygen, nutrients, and therapeutic agents throughout the multilayer construct.

All cell culture reagents and staining solutions were sterile-filtered or supplied sterile and handled under aseptic conditions within a Class II biosafety cabinet.

### Fabrication of the Stacked Paper Culture Platform

The paper-supported multilayer 3D cell culture platform was prepared using the previously reported procedure^20^. Briefly, MDA-MB-231 cells embedded in Matrigel were cultured on individual paper scaffolds and assembled within the 3D-printed culture device to generate an eight-layer construct. Each paper layer was approximately 200 µm thick, resulting in a total culture depth of approximately 1.6 mm. Detailed procedures for device fabrication, scaffold preparation, cell seeding, and assembly have been described previously.

### Cell Culture and Seeding

MDA-MB-231 human breast cancer cells were maintained in complete culture medium under standard cell culture conditions at 37 °C in a humidified atmosphere containing 5% COLJ. For preparation of the paper-supported cultures, a cell suspension at a density of approximately 1 × 10LJ cells mL⁻¹ was prepared. A 2 μL aliquot of the cell suspension was thoroughly mixed with 2 μL of Matrigel to obtain a homogeneous cell–Matrigel suspension with a final volume of 4 μL. The resulting mixture was carefully spotted onto sterile Whatman Grade 1 filter paper substrates. Following seeding, the paper constructs were incubated at 37 °C for approximately 1 min to allow rapid gelation of Matrigel and stabilization of the cell-containing matrix within the porous paper scaffold. Each seeded paper layer was subsequently transferred individually to a well of a 12-well culture plate containing 250 μL of complete culture medium and maintained for 48 h under standard incubation conditions. This pre-culture period allowed cell attachment, proliferation, and establishment within the paper–Matrigel scaffold before formation of the multilayer construct.

After 48 h of pre-culture, each paper layer was gently washed with phosphate-buffered saline (PBS) to remove residual traces of exhausted culture medium. Eight individually cultured paper layers were then sequentially assembled within the custom-designed 3D-printed holder to form the stacked culture construct (L1–L8), corresponding to an overall culture depth of approximately 1.6 mm.

### Drug Treatment

#### Drug preparation and exposure

DOX was dissolved in DMSO and PTX in DMSO to give 1.724 mM and 1.171mMstocks, stored at [-20°C] protected from light, and diluted in complete medium immediately before use. After the eight-layer constructs (L1–L8) were assembled in the 3D-printed holder, varying concentration of drug-containing medium was added to the top face of the stack, and constructs were incubated for 48 h at 37 °C and 5% COLJ without medium exchange. Untreated controls were processed in parallel, and viability in each layer was normalised to the same layer of the control (Section 2.6). Each condition was tested in three independent constructs prepared on separate days.

### Single-Drug Treatment

DOX was applied at 0.25, 0.5, 1, 2.5, 5 and 10 µM, and PTX at 2.5, 5, 10, 25 and 50 nM and 1 µM. For time-dependent experiments, DOX at 5 µM, PTX at 10 nM, and the combination at 1 μM DOX + 10 nM PTX were applied for 24, 48, 72, and 96 h.

### Combination Treatment

DOX and PTX were combined at a fixed DOX:PTX molar ratio of 100:1. Five pairs were tested: 0.25 µM + 2.5 nM, 0.5 µM + 5 nM, 1 µM + 10 nM, 2.5 µM + 25 nM and 5 µM + 50 nM. These spanned low to near-complete cytotoxicity in the single-agent data. Exposure followed Section 2.4.1.

### Layer Separation and Fluorescence Imaging

Following drug treatment, the multilayer constructs were de-stacked, and each paper layer (L1–L8) was processed individually to assess the spatial variation in cellular response across the construct. Cell viability was evaluated using Calcein AM and propidium iodide (PI) staining to visualize viable and membrane-compromised cells, respectively. Following staining, the individual paper layers were incubated according to the manufacturer’s recommended conditions and imaged using fluorescence microscopy.

Multiple fields of view (FOVs) were acquired from each layer under identical imaging conditions. Microscope settings, including magnification, exposure time, illumination intensity, and gain, were kept constant across all layers and treatment groups to ensure direct comparability of fluorescence measurements. The same image-processing and thresholding criteria were subsequently applied to all acquired images to minimize variability in the analysis. Fluorescence images from the live- and dead-cell channels were analyzed layer by layer for subsequent quantitative assessment of cell viability.

### Image Analysis and Viability Quantification

Fluorescence images obtained following Calcein AM and propidium iodide (PI) staining were analyzed using a custom Python-based image-processing workflow, with ImageJ (National Institutes of Health, USA) used for independent validation. All images were acquired under identical microscope settings, including exposure time, gain, illumination intensity, and magnification, to ensure consistency across experimental conditions. For live-cell quantification, RGB fluorescence images were imported into Python using OpenCV, and the green channel corresponding to Calcein AM fluorescence was extracted. Images were converted to 8-bit grayscale (0–255 intensity range) before quantitative analysis. Fluorescence intensity was quantified over the entire image without manual thresholding or region-of-interest selection, thereby minimizing operator-dependent bias and maintaining a consistent analysis procedure across all samples.

For each image, mean fluorescence intensity and the corresponding intensity statistics were calculated using NumPy, and the resulting data were exported for subsequent analysis. To verify the accuracy of the automated workflow, representative fluorescence images spanning a broad range of fluorescence intensities were independently analyzed using ImageJ following the same processing sequence of channel separation, green-channel selection, 8-bit conversion, and intensity measurement. The Python- and ImageJ-derived measurements showed excellent agreement (R² = 1.000; Figure S1), supporting the use of the automated workflow for subsequent viability quantification. Cell viability was quantified using the normalized live-cell fluorescence intensity relative to the untreated control according to equations (1) and (2)

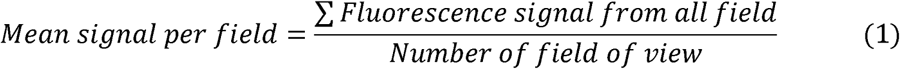

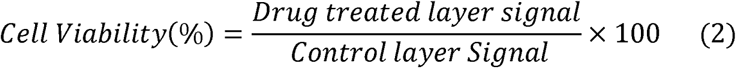

## Drug Interaction Analysis

The interaction between doxorubicin (DOX) and paclitaxel (PTX) was evaluated using the Bliss independence model, which assumes independent drug action and estimates the expected combined response in the absence of interaction. Normalized cell viability (V, %) obtained from the single-drug and combination treatments was converted to inhibition (E, %) as:

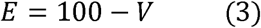

where is the normalized cell viability (%) and E is the corresponding inhibition (%). The expected inhibition for each DOX–PTX combination was calculated using the Bliss independence equation Eq. 4.

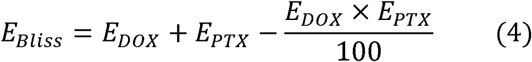

Where E_DOX_ and E_PTX_ denote the inhibitory effects produced by doxorubicin and paclitaxel individually at the corresponding concentrations. The experimentally observed inhibitory effect of the combination treatment E_observed_ was then compared with the Bliss-predicted effect E_Bliss_. The Bliss interaction score was calculated according to Eq.(5).

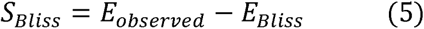

Positive S_Bliss_ values indicate synergy, negative values indicate antagonism, and values close to zero indicate an additive response. Bliss scores were calculated independently for each paper layer (L1–L8) across the tested DOX–PTX combinations to assess concentration- and depth-dependent changes in drug interaction. The resulting scores were visualized as heat maps to reveal spatial patterns of synergy and antagonism across the multilayer culture.

To account for experimental variability, the confidence associated with each Bliss interaction was further assessed using Monte Carlo simulation. For each treatment condition, the experimentally measured viability values from biological triplicates were represented by their mean and standard deviation. Random viability values were repeatedly sampled from these distributions for the corresponding DOX, PTX, and combination treatments. For each iteration, the sampled viability values were converted to inhibition, the Bliss-predicted inhibition was calculated using Eq. (4), and the corresponding Bliss score was obtained using Eq. (5). The probability of synergy was then calculated as the fraction of Monte Carlo iterations yielding a positive Bliss score. The probability of synergy was calculated using Eq. (6):

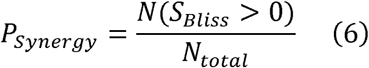

Where N(S_Bliss_ > 0) is the number of simulations producing a positive Bliss score and is the total number of Monte Carlo iterations. Values approaching 1 indicate greater confidence in synergy, whereas values approaching 0 indicate greater confidence in antagonism.

### Dataset Construction for Machine Learning

A dataset of 696 observations spanning 232 unique experimental conditions was assembled from the cell viability measurements obtained under single-drug and combination treatments. Each condition was represented by three biological replicates, which were retained as separate observations instead of being averaged. Every observation was described by four input variables: DOX concentration (µM), PTX concentration (nM), treatment duration (h) and paper layer (L1–L8, encoded as an integer from 1 to 8). The target variable was normalised cell viability (%). For single-drug treatments, the concentration of the absent drug was set to zero.

To prevent information leakage, observations were assigned to groups defined by a unique combination of DOX concentration, PTX concentration, treatment duration and layer. All replicates of a condition therefore belonged to one group, and each group was placed entirely in either the training or the validation set during grouped cross-validation. The complete dataset, comprising the input variables and the corresponding viability values, is provided in the Supplementary Information (Raw data.xlsx).

### Machine-Learning Model Development and Validation

Seven regression algorithms were compared for predicting normalized cell viability from four input variables: doxorubicin (DOX) concentration, paclitaxel (PTX) concentration, treatment duration, and scaffold layer number. These algorithms included linear regression (LR), decision tree (DT), random forest (RF), support vector regression (SVR), gradient boosting (GB), extreme gradient boosting (XGBoost), and categorical boosting (CatBoost). The models were implemented in Python using scikit-learn, XGBoost (version 3.0.5), and CatBoost (version 1.2.10). Input features were standardized for SVR, whereas tree-based models were trained using unscaled feature values. Hyperparameters were optimized using randomized search (RandomizedSearchCV, 20 iterations), maximizing the coefficient of determination (R²) within an inner four-fold grouped cross-validation framework. Model generalization was evaluated using an outer five-fold grouped cross-validation procedure, ensuring that replicate observations belonging to the same experimental condition were assigned to the same fold.

To quantify how the splitting strategy affects apparent accuracy, five schemes were compared: random 80:20 holdout, conventional five-fold cross-validation, grouped five-fold cross-validation, and grouped nested cross-validation with five and ten outer folds. The first two allow replicates of one condition to appear in both training and validation sets, and were included only to show the resulting optimism.

Grouped nested five-fold cross-validation was the primary framework for model comparison. In each outer fold, a subset of groups was held out for validation, and hyperparameters were selected using only the remaining groups through the inner loop, so held-out groups played no part in fitting or tuning. Performance was quantified by the coefficient of determination (R²), root-mean-square error (RMSE) and mean absolute error (MAE), reported as mean ± SD across the five outer folds. Test R² refers to the value pooled over all out-of-fold predictions, and training R² to the training folds. The model with the highest mean validation R² was selected for interpretation, with RMSE and MAE used to confirm the ranking. For the partial dependence and SHAP analyses, the selected model was refitted on the complete dataset using the optimal hyperparameters identified through randomized hyperparameter search (RandomizedSearchCV) with four-fold grouped cross-validation, using the coefficient of determination (R²) as the optimization criterion.

### Model Interpretation

The selected XGBoost model was interpreted using SHapley Additive exPlanations (SHAP; Python package shap, version to quantify the contributions of individual input variables to predicted cell viability. For global model interpretation, the XGBoost model was refitted on the complete dataset using the optimal hyperparameters selected through randomized hyperparameter search (RandomizedSearchCV) with four-fold grouped cross-validation, maximizing the coefficient of determination (R²). SHAP values were subsequently calculated for the complete dataset using the TreeExplainer algorithm. Global feature importance was determined from the mean absolute SHAP values, while SHAP beeswarm and dependence plots were used to examine the magnitude, direction, and variation of individual feature contributions across experimental conditions. As the model predicted normalized cell viability expressed as a percentage, SHAP values were reported in percentage points of predicted viability.

Partial dependence plots (PDPs) were generated for DOX concentration, PTX concentration, treatment duration, and scaffold layer position using the partial dependence functionality implemented in scikit-learn (sklearn.inspection.partial_dependence). These plots characterized the average marginal influence of each input variable on model-predicted cell viability by varying the selected feature while averaging model predictions over the observed values of the remaining input variables. Pairwise SHAP interaction values were additionally calculated using the shap_interaction_values method of TreeExplainer to quantify model-attributed interactions between experimental variables, with particular emphasis on DOX–PTX interactions. Both SHAP and PDP analyses were interpreted as descriptions of the fitted model’s predictive behavior rather than direct evidence of causal relationships.

To investigate the correspondence between model-derived and experimentally quantified drug interactions, out-of-fold (OOF) SHAP interaction contributions for DOX–PTX were compared with the corresponding experimental Bliss excess scores. OOF interaction values were obtained using an outer five-fold GroupKFold procedure, with experimental conditions defined by the combination of DOX concentration, PTX concentration, treatment duration, and scaffold layer position. All replicate observations belonging to the same experimental condition were assigned to the same fold to prevent condition-level data leakage. Within each outer-training partition, XGBoost hyperparameters were optimized using randomized search with four-fold grouped cross-validation (20 sampled hyperparameter configurations; R² optimization). The optimized model was subsequently refitted on the corresponding outer-training partition and used to calculate SHAP interaction values exclusively for the held-out validation observations. Thus, each experimental condition was evaluated using a model trained without observations from that condition.

For each held-out observation, the DOX–PTX interaction contribution was extracted from the off-diagonal element corresponding to DOX and PTX in the SHAP interaction matrix. Specifically, the single (DOX, PTX) matrix entry was used rather than the sum of the symmetric (DOX, PTX) and (PTX, DOX) entries; consequently, the reported interaction contribution represents one-half of the total pairwise interaction attribution under the SHAP interaction decomposition. Because the model predicted cell viability, the extracted DOX–PTX interaction contributions were multiplied by −1 to express their effects in the inhibition direction, consistent with the sign convention adopted for experimental Bliss excess scores. Interaction values from replicate observations belonging to the same experimental condition were averaged to obtain a single condition-level OOF interaction estimate.

The condition-averaged OOF DOX–PTX interaction contributions were matched with experimentally determined Bliss excess scores using the corresponding DOX concentration, PTX concentration, treatment duration, and scaffold layer number. The concentration-dependent analysis at 48 h included five DOX–PTX combinations across eight scaffold layers (n = 40 matched experimental conditions). For the time-resolved analysis, interaction contributions were compared with Bliss excess scores across eight scaffold layers and four treatment durations (24, 48, 72, and 96 h), yielding n = 32 matched conditions for the selected drug combination. Associations between OOF SHAP interaction contributions and experimental Bliss excess scores were evaluated using Pearson’s correlation coefficient (r) and Spearman’s rank correlation coefficient (ρ). These analyses were intended to assess the correspondence between model-attributed drug interactions and experimentally observed deviations from Bliss independence, rather than to establish their mathematical equivalence.

## Statistical Analysis

All experiments were performed in biological triplicates unless otherwise stated, and data are presented as mean ± standard deviation (SD). Statistical calculations, data processing, and machine-learning analyses were performed using Python (version 3.10.20) with NumPy (version 1.26.4), pandas (version 2.3.3), SciPy (version 1.15.2), scikit-learn (version 1.7.2), XGBoost (version 3.0.5), CatBoost (version 1.2.10), SHAP (version 0.49.1), and Matplotlib (version 3.10.9). SHAP-based model interpretation was performed using TreeExplainer from the SHAP library, whereas partial dependence plots (PDPs) were generated using the partial dependence functionality implemented in scikit-learn.

For machine-learning analysis, model performance was evaluated using the coefficient of determination (R²), root mean square error (RMSE) and mean absolute error (MAE). The best-performing model was subsequently selected for SHAP-based interpretation of feature importance and prediction behavior. For drug interaction studies, Bliss interaction scores and probability-of-synergy values were calculated independently for each layer-concentration combination. Monte Carlo simulations were performed using 10,000 iterations to account for experimental variability and estimate confidence in the observed interactions.

## Result

### Concentration, Time, and Depth-Dependent Therapeutic Responses in the Multilayer Tumor Model

Figure 1 summarizes the concentration-, time-, and layer-dependent responses of MDA-MB-231 cells to DOX, PTX, and DOX+PTX combination treatment. Across all treatment groups, increasing drug concentration and prolonged exposure generally reduced cell viability; however, the magnitude of cytotoxicity varied considerably across the eight layers, demonstrating a spatially heterogeneous treatment response within the multilayer construct.

**Fig. 1.**
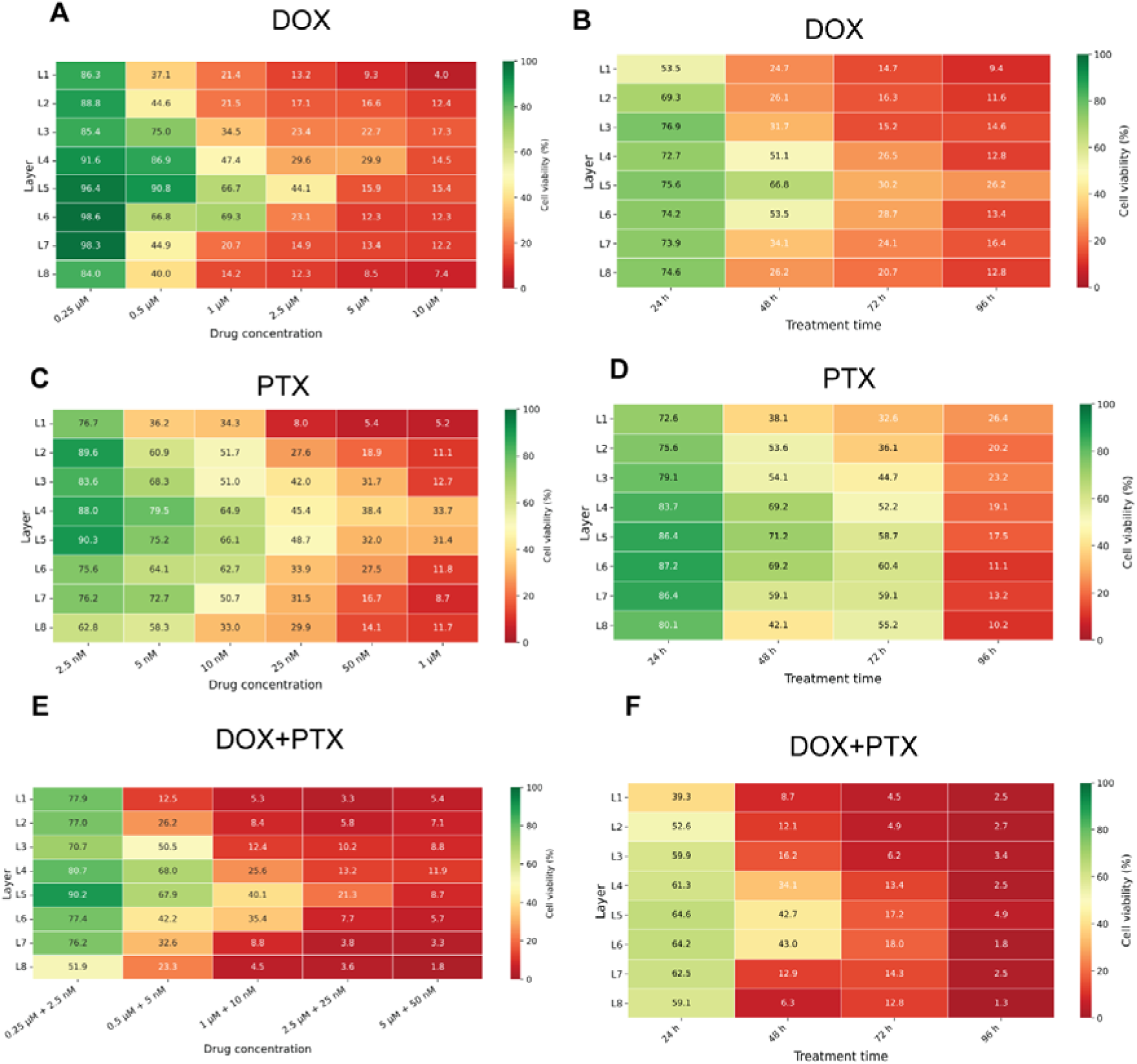
Concentration-, time-, and layer-dependent drug response in the multilayer paper-supported 3D culture. Cell viability across layers L1–L8 following 48 h treatment with increasing concentrations of (A) DOX, (B) PTX, and (C) DOX+PTX, and following treatment with fixed concentrations of (D) DOX, (E) PTX, and (F) DOX+PTX for 24–96 h. Values within the heatmaps represent mean normalized cell viability (%) from biological triplicates.

DOX produced a pronounced concentration-dependent reduction in cell viability (Fig. 1A). At 0.25 µM, viability remained relatively high across the construct (84.0–98.6%), whereas increasing the concentration to 0.5–1 µM produced substantial layer-to-layer differences. At 1 µM, for example, viability ranged from 14.2% in L8 to 69.3% in L6. At higher concentrations (2.5–10 µM), viability decreased markedly throughout the construct, reaching 4.0% in L1 and 7.4% in L8 at 10 µM. Notably, intermediate layers, particularly L4–L6, frequently retained higher viability than the superficial and deeper layers, indicating a non-monotonic depth-dependent response rather than a simple progressive decrease in viability with layer position.

PTX similarly produced concentration-dependent cytotoxicity, although the reduction in viability was comparatively more gradual (Fig. 1B). At 2.5 nM, viability ranged from 62.8% to 90.3%, while increasing the concentration to 25–50 nM substantially reduced viability across all layers. At 50 nM, viability ranged from 14.1% in L8 to 38.4% in L4. Even at 1 µM PTX, L4 and L5 retained viabilities of 33.7% and 31.4%, respectively, compared with 5.2% in L1 and 11.7% in L8, further demonstrating layer-dependent heterogeneity in treatment response.

The DOX+PTX combination produced a stronger overall reduction in cell viability than either single-drug treatment across the tested concentration pairs (Fig. 1C). At the lowest combination (0.25 µM DOX + 2.5 nM PTX), viability ranged from 51.9% to 90.2%. Increasing the combination to 1 µM DOX + 10 nM PTX reduced viability below 40% in all layers, while the highest combination (5 µM DOX + 50 nM PTX) reduced viability to 1.8–11.9% across the construct. These observations demonstrate enhanced cytotoxicity under combination treatment; however, whether this enhancement exceeded the expected independent effects of the two drugs was subsequently evaluated using Bliss interaction analysis.

The time-dependent experiments further demonstrated that treatment response evolved substantially with exposure duration (Fig. 1D–F). Under DOX treatment (Fig. 1D), viability decreased progressively between 24 and 96 h across all layers. At 24 h, viability remained between 53.5% and 76.9%, whereas by 96 h it had decreased to 9.4–26.2%. Layer-dependent differences persisted throughout the treatment period, with L5 exhibiting comparatively higher viability at later time points.

PTX treatment showed a similar but comparatively less pronounced temporal response (Fig. 1E). Viability at 24 h remained high across the construct (72.6–87.2%) and progressively decreased with exposure time. At 48 h, viability ranged from 38.1% to 71.2%, while at 96 h it decreased to 10.2–26.4%. As observed in the concentration-dependent experiments, the response was spatially heterogeneous, with intermediate layers generally retaining greater viability than several superficial and deeper layers.

The combination treatment resulted in the most pronounced time-dependent cytotoxic response (Fig. 1F). At 24 h, viability ranged from 39.3% to 64.6%, but decreased sharply by 48 h to 6.3–43.0%. Continued exposure further reduced viability to 4.5–18.0% at 72 h and only 1.3–4.9% at 96 h. Thus, prolonged combination treatment progressively compressed the layer-dependent viability range toward a low-survival state across the entire construct.

Collectively, these results demonstrate that therapeutic response in the multilayer model was jointly dependent on drug concentration, exposure time, and layer position. Although increasing concentration and treatment duration generally enhanced cytotoxicity, the response across the tissue depth was distinctly non-monotonic, with intermediate layers frequently exhibiting greater survival than superficial and deeper regions. The particularly strong reduction in viability produced by DOX+PTX motivated subsequent quantitative assessment of drug interaction using Bliss independence analysis.

### Depth-Dependent Drug Interactions Reveal Spatially Heterogeneous Synergy

To further investigate whether the enhanced efficacy observed following combination treatment resulted from true drug synergy or simply additive effects, the interaction between doxorubicin (DOX) and paclitaxel (PTX) was evaluated using the Bliss independence model, and the confidence associated with the observed interactions was assessed using probability-of-synergy analysis (Figure 2). The results revealed that drug interactions varied considerably as a function of both concentration and tissue depth, demonstrating pronounced spatial heterogeneity within the multilayer tumor model.

**Figure 2.**
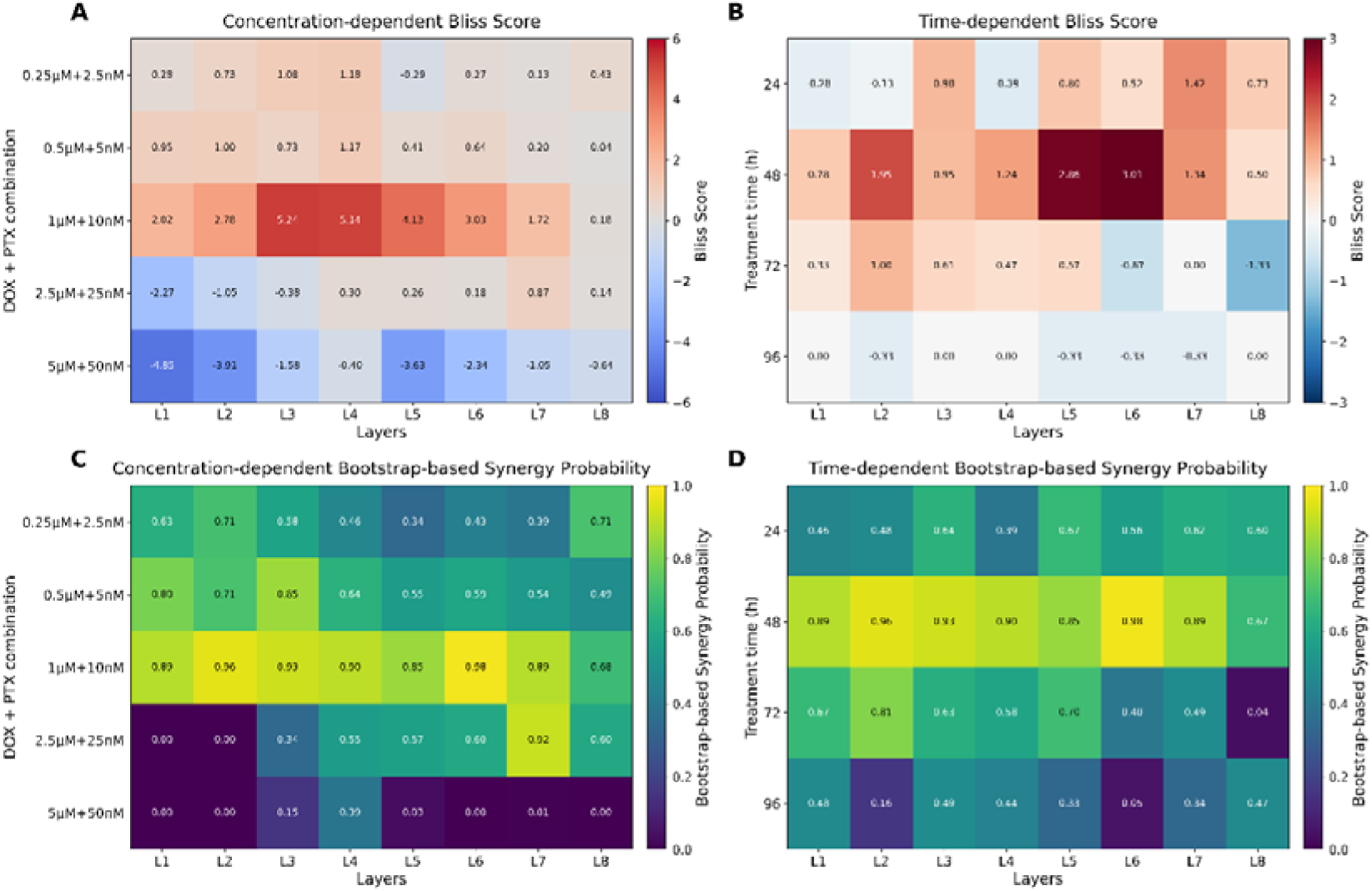
Layer-resolved drug interaction analysis reveals depth-dependent synergy and antagonism in doxorubicin–paclitaxel combination therapy. (A) Bliss synergy score heatmap showing the magnitude and direction of drug interactions across tissue depth (L1–L8) and concentration combinations. Positive Bliss scores indicate synergistic interactions, whereas negative values indicate antagonistic interactions. (B) Probability-of-synergy heatmap generated using Monte Carlo simulation, showing the likelihood that the observed combination response exceeded the Bliss-predicted response. Strong synergy was observed for the 1 μM DOX + 10 nM PTX combination, particularly within the intermediate layers (L3–L6), while the highest concentration pair (5 μM DOX + 50 nM PTX) exhibited pronounced antagonism across most layers.

At the lowest concentration pair (0.25 μM DOX + 2.5 nM PTX), mild synergistic interactions were observed across most layers, with Bliss scores ranging from 0.13 to 1.18. The strongest synergy was detected in the intermediate layers, particularly L3 and L4, whereas L5 exhibited a slightly negative Bliss score (−0.29), suggesting weak antagonism. Consistent with these observations, the probability-of-synergy analysis yielded values greater than 0.75 for most layers, indicating a moderate likelihood that the observed responses exceeded the Bliss-predicted effects. These results suggest that low-dose combination therapy provides only limited synergistic benefit throughout the construct.

A markedly different interaction profile emerged at the intermediate concentration pair of 1 μM DOX + 10 nM PTX. Under these conditions, the highest Bliss scores observed in the entire study were obtained, reaching values of 5.24 and 5.14 in L3 and L4, respectively. Strong positive interactions were also observed in L5 (4.13) and L6 (3.03), indicating substantial enhancement of therapeutic efficacy beyond that predicted from the individual drug responses. Importantly, the probability-of-synergy values approached unity across nearly all layers, with probabilities ranging between 0.99 and 1.00 for L1–L7. The close agreement between the Bliss and probability analyses provides strong evidence that this concentration pair represents the optimal synergistic window within the multilayer tumor model. Interestingly, the strongest synergistic interactions occurred within the intermediate layers rather than the superficial layer, suggesting that local microenvironmental conditions strongly influence combination efficacy.

At higher concentrations, the nature of the drug interaction became increasingly dependent on tissue depth. For example, the 2.5 μM DOX + 25 nM PTX combination exhibited antagonistic behavior in the superficial layers, with Bliss scores of −2.27, −1.05, and −0.38 in L1, L2, and L3, respectively. In contrast, positive Bliss scores were observed in the deeper layers, accompanied by substantially higher probabilities of synergy. The probability values increased from less than 0.15 in the superficial layers to greater than 0.90 in L4, L5, and L7, indicating a transition from antagonistic to synergistic behavior across tissue depth. These findings demonstrate that the same concentration pair can generate fundamentally different therapeutic interactions depending on spatial location within the construct.

The highest-concentration pair (5 μM DOX + 50 nM PTX) produced a striking shift toward antagonism across the multilayer model. All layers exhibited negative Bliss scores, with values ranging from −4.85 in L1 to −0.64 in L8. Furthermore, probability-of-synergy values remained below 0.10 for most layers, confirming the robustness of the observed antagonistic interactions. This result is particularly noteworthy because it indicates that increasing drug concentration does not necessarily enhance therapeutic synergy. Instead, excessive drug exposure appears to diminish cooperative interactions and promote antagonistic effects. To further assess the robustness of the observed interaction patterns, Monte Carlo-based uncertainty and antagonism analyses were performed (Figure S3, Supplementary Information). The results confirmed that the strong synergistic interactions observed for the 1 μM DOX + 10 nM PTX combination and the antagonistic interactions observed at the highest concentration pair remained consistent despite experimental variability.

Overall, both the Bliss independence analysis and probability-of-synergy assessment revealed that drug interactions were highly dependent on tissue depth and treatment concentration. The strongest and most statistically robust synergy was consistently observed for the 1 μM DOX + 10 nM PTX combination, particularly within the intermediate layers (L3–L6), whereas the highest concentration pair produced pronounced antagonism throughout the construct. These findings highlight the importance of considering spatial heterogeneity when evaluating combination therapies and demonstrate that optimal therapeutic interactions occur within a specific concentration window rather than through simple dose escalation.

### Predictive performance and comparative evaluation of machine-learning models

Seven machine-learning models were evaluated to predict cell viability from DOX concentration, PTX concentration, treatment duration, and layer position. Model performance was assessed using five-fold grouped nested cross-validation, in which replicate observations belonging to the same experimental condition were retained within the same validation fold. This approach minimized information leakage between training and validation datasets while allowing hyperparameter optimization within the training folds. The predictive performance of the models was evaluated using the coefficient of determination (R²), root mean squared error (RMSE), and mean absolute error (MAE).

Figure 3 presents parity plots comparing experimentally measured cell viability with model predictions. Linear regression exhibited the weakest predictive performance, with considerable deviations from the line of perfect agreement (Fig. 3A). Its predictions were concentrated within a relatively narrow viability range, resulting in poor representation of both low- and high-viability responses. This behavior suggests that a simple linear relationship between the experimental variables and cell viability was insufficient to describe the observed drug-response patterns.

**Figure 3.**
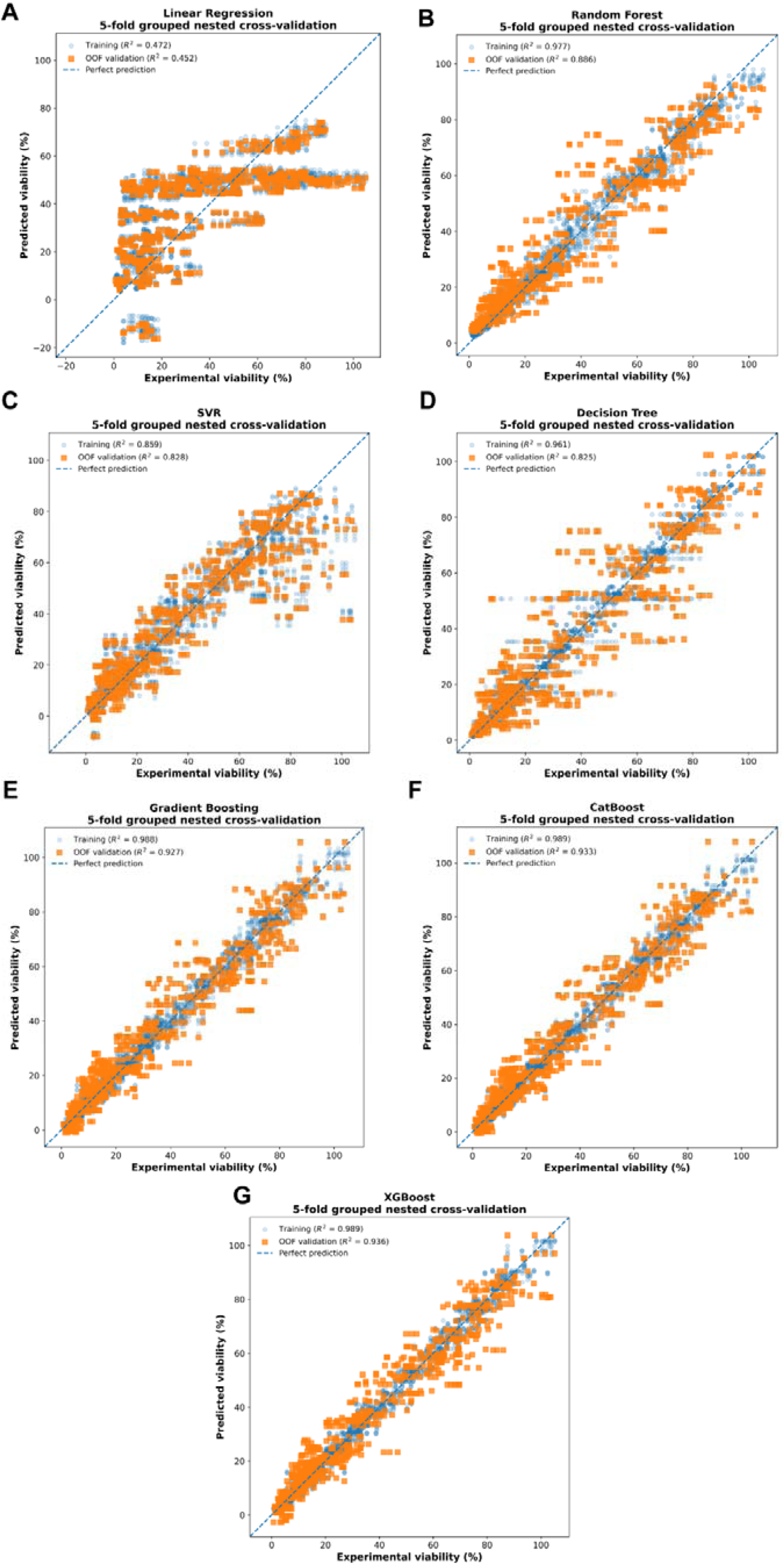
Predictive performance of machine-learning models for cell viability. Parity plots comparing experimentally measured and model-predicted cell viability using five-fold grouped nested cross-validation for (A) linear regression, (B) random forest, (C) support vector regression, (D) decision tree, (E) gradient boosting, (F) CatBoost, and (G) XGBoost. Training and out-of-fold (OOF) predictions are shown, with the dashed diagonal indicating perfect agreement between experimental and predicted values. XGBoost achieved the highest pooled OOF predictive performance (R² = 0.936).

Nonlinear machine-learning models demonstrated substantially improved predictive performance (Fig. 3B–D). Random forest, support vector regression (SVR), and decision tree captured a greater proportion of the experimental variability, although deviations from the ideal prediction line remained evident. Random forest exhibited better overall agreement than SVR and decision tree, whereas the latter models showed greater dispersion, particularly at intermediate and higher viability values.

The boosting-based models provided the closest agreement between experimental and predicted viability (Fig. 3E–G). Gradient boosting, CatBoost, and XGBoost produced predictions more tightly distributed around the line of perfect agreement across the measured viability range. Among these models, XGBoost achieved the highest out-of-fold predictive performance, followed closely by CatBoost and gradient boosting.

The quantitative performance metrics further supported these observations (Table 1). XGBoost achieved the highest mean validation R² (0.936 ± 0.015), together with the lowest RMSE (7.06 ± 0.96 percentage points) and MAE (5.41 ± 0.48 percentage points). CatBoost (R² = 0.932 ± 0.019) and gradient boosting (R² = 0.926 ± 0.022) exhibited similarly strong predictive performance. Random forest achieved a validation R² of 0.885 ± 0.038, whereas SVR and decision tree yielded lower values of 0.827 ± 0.014 and 0.819 ± 0.096, respectively. Linear regression showed the lowest validation accuracy (R² = 0.444 ± 0.053), with substantially higher prediction errors than the nonlinear models.

**Table 1.**
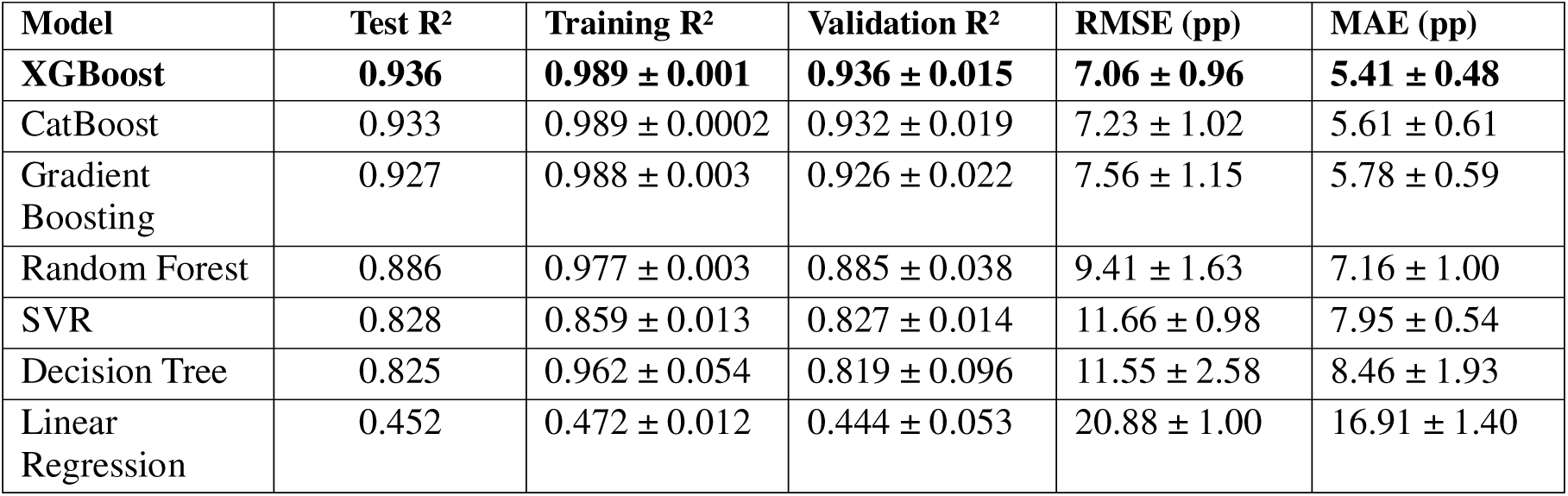
Predictive performance of machine-learning models under five-fold grouped nested cross-validation.

The difference between training and validation performance was also apparent across the evaluated models. XGBoost achieved a mean training R² of 0.989 ± 0.001 compared with a validation R² of 0.936 ± 0.015, indicating some reduction in predictive accuracy on held-out experimental conditions. Nevertheless, its consistently high validation R² and comparatively low prediction errors demonstrate strong predictive performance under the grouped validation framework.

Overall, the superior performance of nonlinear models indicates that the concentration-, time-, and layer-dependent drug responses are not adequately described by a simple linear representation. Although CatBoost and XGBoost exhibited closely comparable performance, XGBoost achieved the highest numerical validation R² and lowest prediction errors among the evaluated models. It was therefore selected for subsequent partial dependence and SHAP analyses to investigate the contributions of individual experimental variables and their interactions to predicted cell viability.

### Comparative model performance and learning-curve analysis

Figure 4A compares the predictive performance of the seven regression models under five-fold grouped nested cross-validation. The boosting-based models consistently achieved the highest validation accuracy, with XGBoost exhibiting the highest mean R² (0.936 ± 0.015), followed closely by CatBoost (0.932 ± 0.019) and gradient boosting (0.926 ± 0.022). Random forest showed comparatively lower performance (R² = 0.885 ± 0.038), while support vector regression and decision tree exhibited further reductions in predictive accuracy. Linear regression performed substantially worse than the nonlinear models, indicating the limitations of a simple linear representation of the experimental drug-response data. The relatively small variability in validation R² for the boosting-based models further suggests consistent predictive performance across the grouped validation folds.

**Figure 4.**
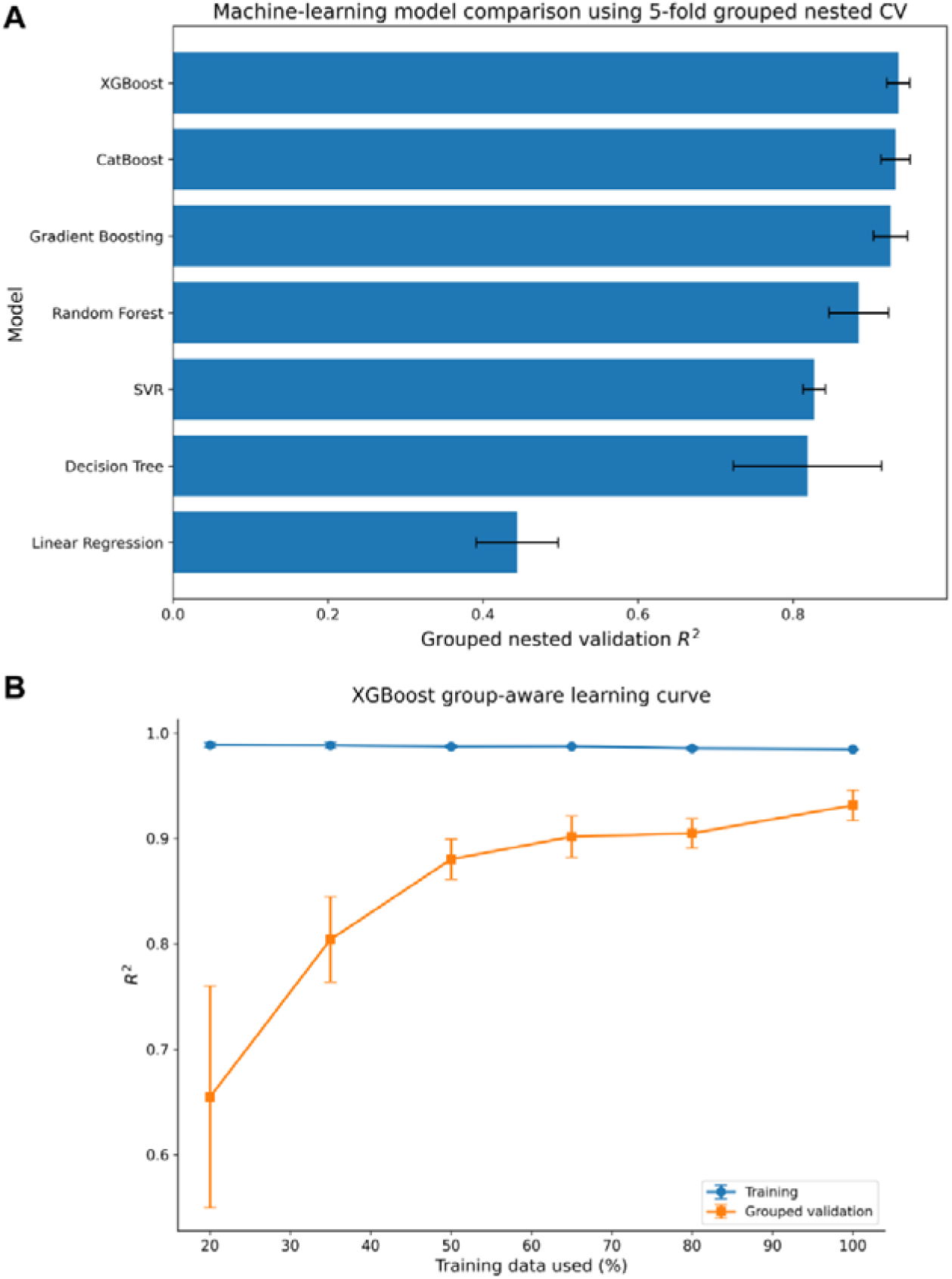
Machine-learning model comparison and learning-curve analysis. (A) Comparison of validation R² across seven regression models using five-fold grouped nested cross-validation. Bars represent mean validation R², and error bars indicate standard deviation across the outer folds. (B) Group-aware learning curve of XGBoost showing training and validation R² as a function of training-set fraction. Error bars represent standard deviation across grouped validation folds.

To examine the influence of training-set size on model generalization, a group-aware learning-curve analysis was performed for XGBoost (Fig. 4B). The training R² remained consistently high (approximately 0.98–0.99) across the evaluated training fractions, whereas validation performance improved progressively with increasing training data. At 20% of the available training data, the mean validation R² was approximately 0.65, increasing to 0.80 at 35% and 0.88 at 50%. Further improvements were observed at larger training fractions, with validation R² reaching approximately 0.93 when the full training dataset was used.

The difference between training and validation performance decreased as the training fraction increased, indicating improved generalization with greater representation of experimental conditions. Validation variability was also more pronounced at smaller training fractions and generally decreased as additional data were included. Although a training–validation gap remained at the largest training fraction, the progressive improvement in validation accuracy suggests that XGBoost benefited from increased training data without an apparent deterioration in predictive performance.

Together, these findings support the selection of XGBoost for subsequent model interpretation. Its high validation accuracy, relatively low variability across grouped folds, and improving learning-curve performance demonstrate its suitability for capturing the concentration-, time-, and layer-dependent variation in cell viability within the investigated experimental domain.

### Partial dependence analysis of concentration, time, and layer dependent drug responses

Partial dependence analysis was performed to examine the influence of individual experimental variables on cell viability predicted by the optimized XGBoost model (Fig. 5). The analysis revealed distinct response patterns associated with DOX concentration, PTX concentration, treatment duration, and layer position, highlighting the nonlinear and spatially heterogeneous relationships captured by the model.

**Figure 5.**
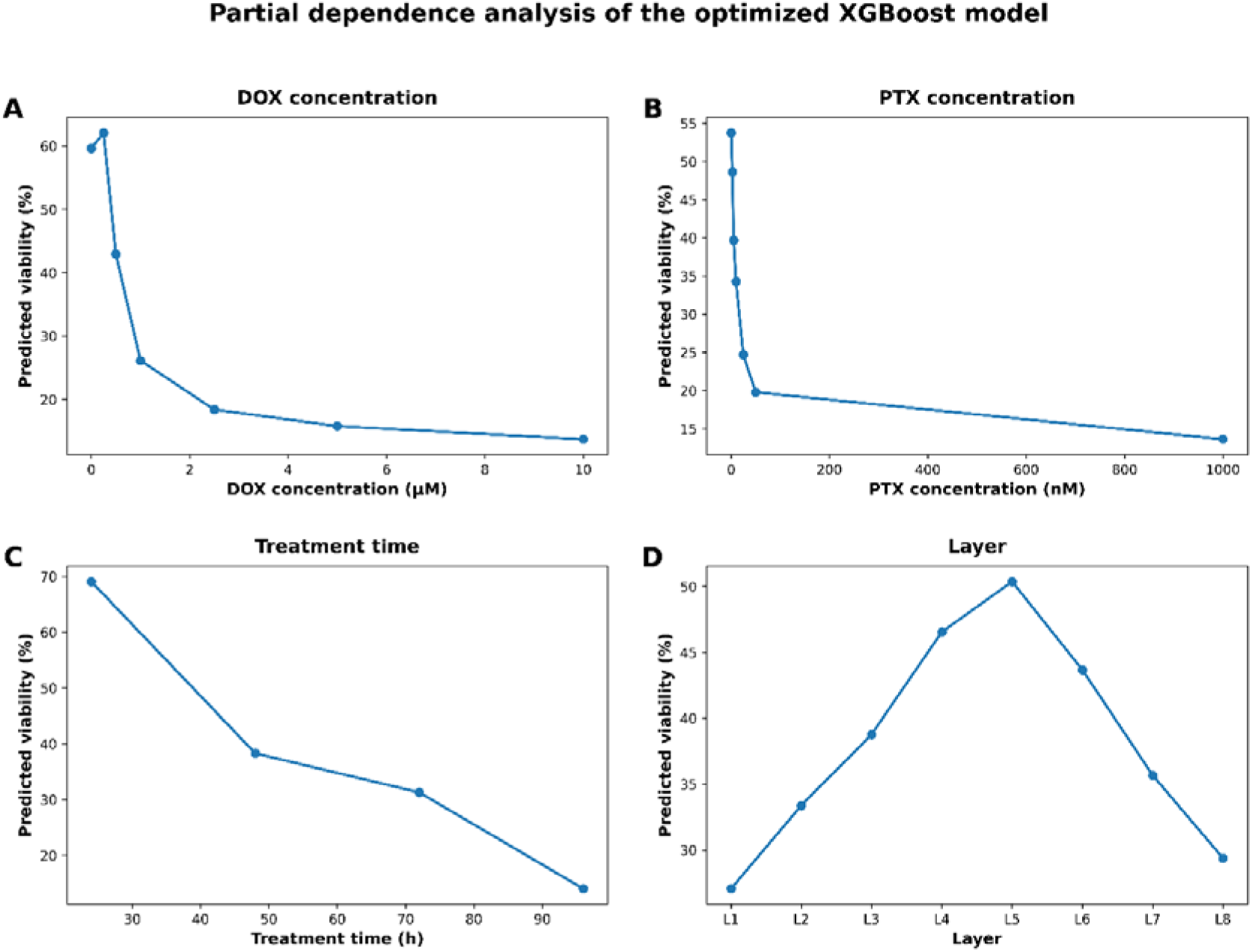
Partial dependence analysis of the optimized XGBoost model. Partial dependence of predicted cell viability on (A) DOX concentration, (B) PTX concentration, (C) treatment duration, and (D) layer position. Each plot represents the average model-predicted viability as the selected feature is varied while averaging over the observed values of the remaining features.

The partial dependence of DOX concentration showed a pronounced nonlinear reduction in predicted cell viability with increasing drug concentration (Fig. 5A). A steep decline was observed at lower concentrations, with predicted viability decreasing from approximately 60% to 26% as DOX concentration increased to 1 µM. Beyond this concentration, the decline became progressively less pronounced, approaching approximately 14% at 10 µM. This pattern indicates that the model captured a strong concentration-dependent response at lower DOX concentrations, followed by a comparatively smaller change in predicted viability at higher concentrations.

A similar nonlinear relationship was observed for PTX concentration (Fig. 5B). Predicted viability decreased sharply over the lower concentration range, reaching approximately 20% at 50 nM, followed by a more gradual decline toward approximately 14% at 1000 nM. The pronounced initial decrease suggests that the model was particularly sensitive to changes in PTX concentration within the lower experimental range, whereas further increases produced comparatively smaller changes in the average predicted response.

Treatment duration exhibited a consistent negative association with predicted cell viability (Fig. 5C). The partial dependence decreased from approximately 69% at 24 h to 38% at 48 h, followed by further reductions to 31% at 72 h and 14% at 96 h. The largest decline occurred between 24 and 48 h, indicating that the model captured a substantial early reduction in viability, with continued cytotoxic effects over prolonged exposure.

In contrast to the concentration- and time-dependent trends, layer position exhibited a distinctly non-monotonic relationship with predicted viability (Fig. 5D). The average predicted viability increased from approximately 27% in L1 to a maximum of 50% in L5, before decreasing to approximately 29% in L8. This pattern indicates that the model captured greater cell survival in intermediate layers than in the superficial and deepest layers. The non-monotonic dependence is consistent with the spatial heterogeneity observed experimentally in Figure 1, where intermediate layers frequently retained higher viability under drug treatment.

Collectively, the partial dependence results demonstrate that XGBoost captured nonlinear concentration-dependent responses, progressive time-dependent reductions in viability, and a non-monotonic dependence on layer position. These findings provide a model-based interpretation of the experimentally observed response heterogeneity and motivate further examination of individual feature contributions and interactions using SHAP analysis.

### SHAP-based interpretation of concentration-, time-, and layer-dependent drug responses

SHapley Additive exPlanations (SHAP) analysis was performed to interpret the predictions of the optimized XGBoost model and quantify the contributions of individual experimental variables to cell viability (Fig. 6). The analysis revealed distinct differences in feature importance, together with nonlinear and spatially heterogeneous contributions to the predicted drug response.

**Figure 6.**
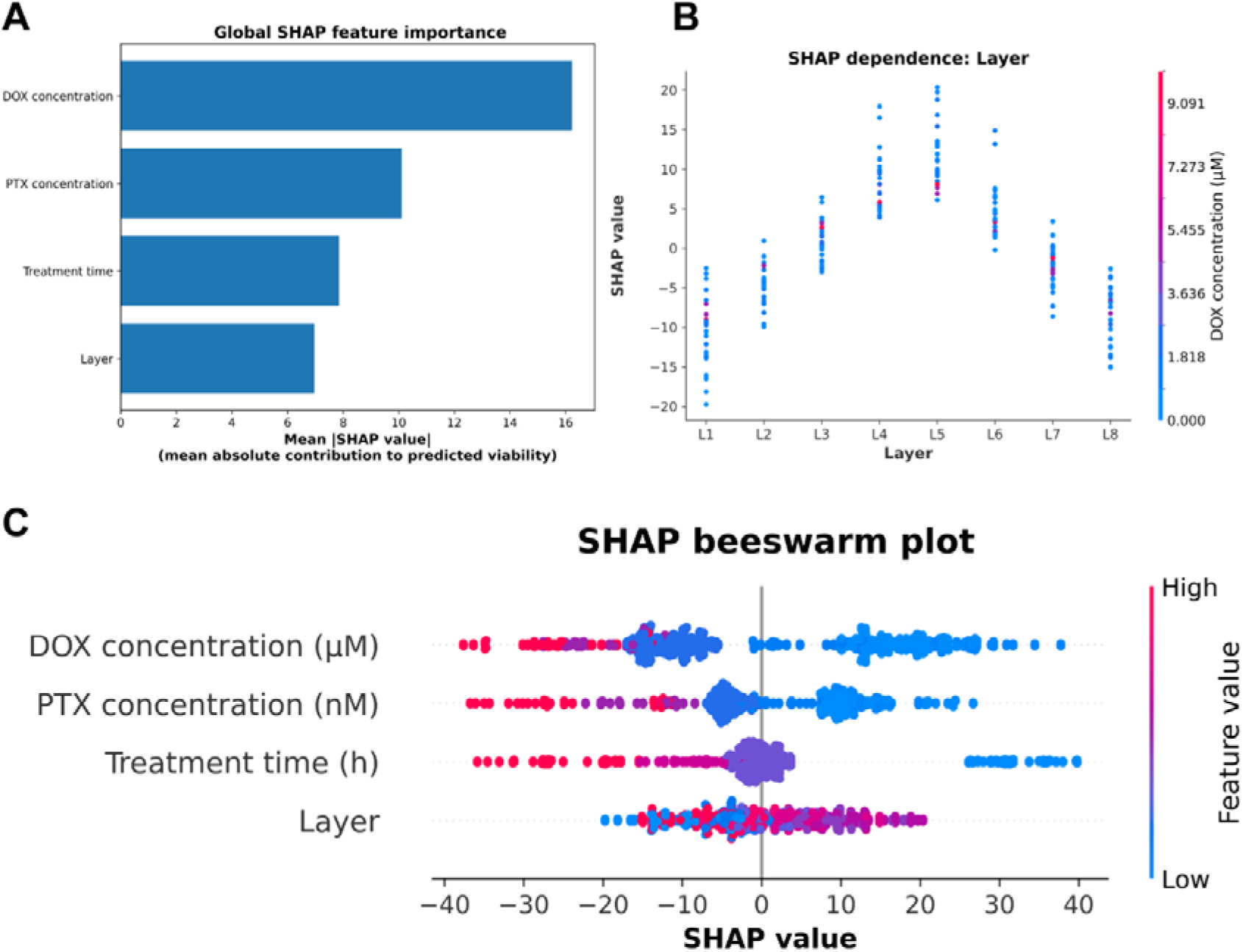
SHAP-based interpretation of XGBoost predictions. (A) Global SHAP feature importance, (B) SHAP dependence of layer position, and (C) SHAP beeswarm analysis of feature contributions to predicted cell viability.

Global SHAP feature importance identified DOX concentration as the dominant predictor of cell viability, followed by PTX concentration, treatment duration, and layer position (Fig. 6A). The mean absolute SHAP values were approximately 16.2, 10.1, 7.8, and 7.0, respectively, indicating that drug concentrations contributed most strongly to variations in model predictions. Although layer position exhibited the lowest global importance among the four variables, its contribution remained substantial, suggesting that spatial position provided additional predictive information beyond drug concentration and exposure duration.

The SHAP dependence analysis further revealed a pronounced non-monotonic contribution of layer position to predicted viability (Fig. 6B). The superficial layers (L1–L2) exhibited predominantly negative SHAP values, indicating contributions toward lower predicted viability relative to the model’s baseline prediction. These contributions progressively increased across L3 and L4, reaching their highest positive values around L5. Beyond this region, SHAP values decreased through L6 and L7 and became predominantly negative in L8. This spatial pattern was consistent with the partial dependence results (Fig. 5D) and the experimentally observed viability profiles (Fig. 1), in which intermediate layers frequently exhibited greater cell survival than the outer layers. The variation in SHAP values within individual layers, together with their distribution across DOX concentrations, further indicated that the contribution of layer position depended on the experimental conditions.

The SHAP beeswarm analysis provided additional insight into the magnitude and direction of individual feature contributions (Fig. 6C). Higher DOX concentrations were predominantly associated with negative SHAP values, indicating reduced predicted viability, whereas lower concentrations generally contributed positively to model predictions. A similar trend was observed for PTX, although its overall contribution was smaller than that of DOX. Treatment duration also exhibited a clear directional effect, with longer exposure times contributing negatively and shorter exposure times contributing positively to predicted viability. In contrast, layer position displayed a broader and less uniform distribution of positive and negative SHAP values, reflecting its non-monotonic influence on the model predictions.

Collectively, the SHAP results demonstrate that drug concentration was the principal determinant of predicted cell viability within the fitted model, while treatment duration and layer position contributed additional variation. The non-monotonic layer-dependent SHAP pattern further supports the ability of XGBoost to capture spatially heterogeneous drug responses that cannot be adequately described by simple linear associations. These findings motivated subsequent examination of pairwise SHAP interactions to investigate how the experimental variables jointly contributed to predicted cell viability.

### SHAP interaction analysis and correspondence with experimental drug synergy

SHAP interaction analysis was performed to examine the combined contributions of experimental variables to XGBoost-predicted cell viability and assess their correspondence with experimentally determined Bliss drug interactions (Fig. 7). The analysis identified substantial differences in pairwise interaction strength, with DOX–PTX exhibiting the highest mean absolute SHAP interaction value (3.191), followed by DOX–layer (1.836), time–layer (1.811), and DOX–time (1.550) interactions (Fig. 7A). In contrast, PTX–layer (0.868) and PTX–time (0.624) exhibited comparatively smaller interaction contributions. These findings indicate that the joint contribution of DOX and PTX concentrations was the most prominent pairwise interaction captured by the XGBoost model.

**Figure 7.**
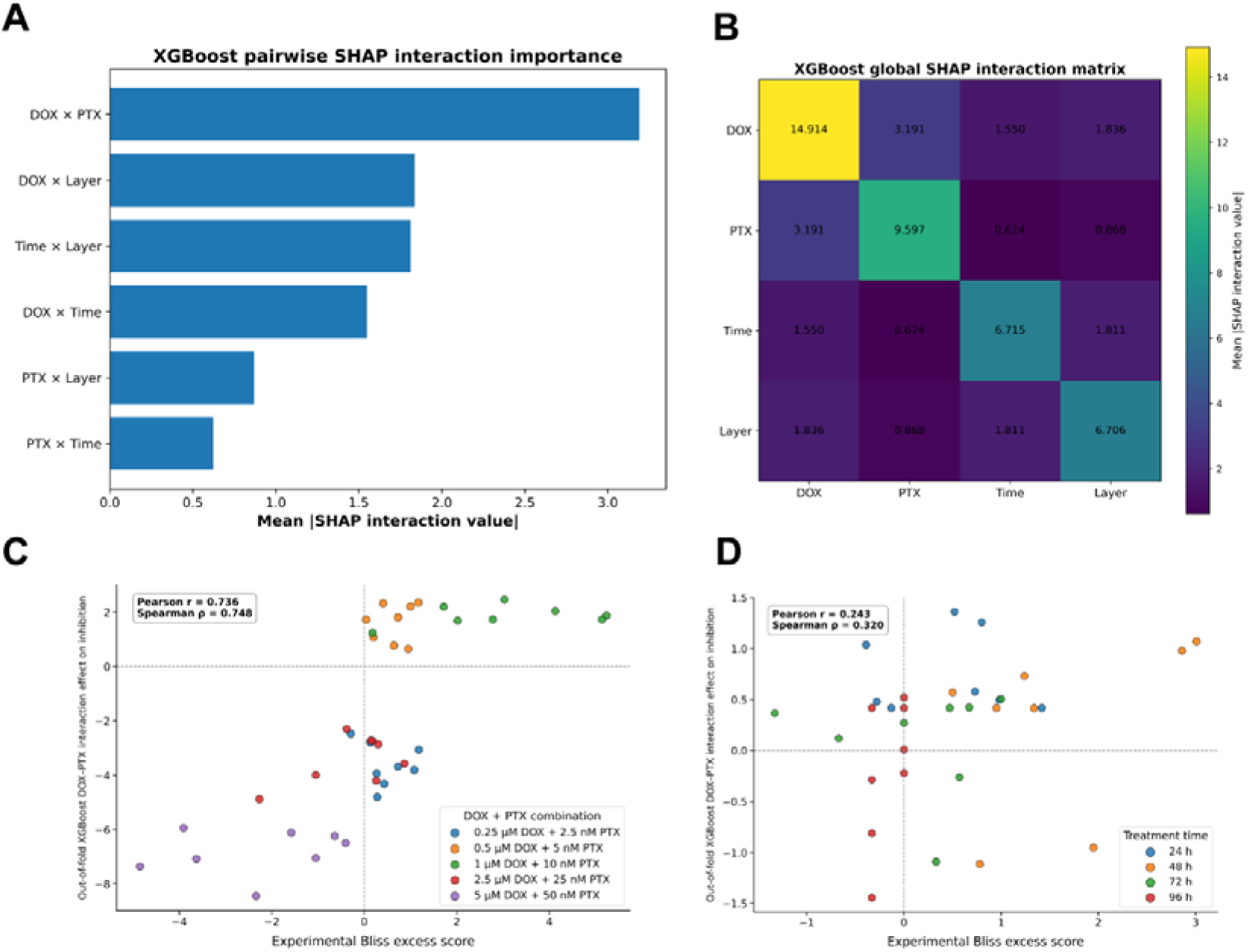
SHAP interaction analysis and correspondence with experimental drug synergy. (A) Mean absolute pairwise SHAP interaction values for the optimized XGBoost model. (B) Global SHAP interaction matrix showing the mean absolute main effects (diagonal) and pairwise interaction contributions (off-diagonal). Correspondence between experimental Bliss excess scores and out-of-fold XGBoost-derived DOX–PTX interaction contributions for (C) concentration-dependent and (D) time-dependent combination treatments. SHAP interaction contributions are expressed in the direction of inhibition, with Pearson and Spearman correlation coefficients and corresponding p-values indicated.

The global SHAP interaction matrix further distinguished the main effects of individual variables from their pairwise interaction contributions (Fig. 7B). DOX concentration exhibited the largest mean absolute main-effect contribution (14.914), followed by PTX concentration (9.597), treatment duration (6.715), and layer position (6.706). Among the off-diagonal interaction terms, DOX–PTX showed the highest magnitude, consistent with the pairwise interaction ranking. The contributions of DOX–layer and time–layer interactions further indicated that layer position, along with drug concentration and exposure duration, contributed to model predictions.

To investigate whether the model-derived DOX–PTX interaction was consistent with experimentally observed drug interactions, out-of-fold XGBoost SHAP interaction values were compared with Bliss excess scores. For the concentration-dependent experiments, a strong positive correspondence was observed between experimental Bliss excess and the XGBoost-derived DOX–PTX interaction effect expressed in the inhibition direction (Fig. 7C). Pearson correlation analysis yielded r = 0.736 (p = 6.22 × 10LJLJ). In contrast, Spearman rank correlation yielded ρ = 0.748 (p = 2.96 × 10LJLJ). These results indicate that experimental conditions exhibiting greater positive Bliss excess generally corresponded to more positive model-derived DOX–PTX interaction contributions. The agreement between Pearson and Spearman correlations further suggests that the correspondence was evident in both the numerical values and their relative ranking across experimental conditions.

In contrast, the time-dependent analysis at a fixed drug combination showed a weaker positive correspondence (Fig. 7D). Pearson and Spearman correlations were r = 0.243 (p = 0.181) and ρ = 0.320 (p = 0.074), respectively. Neither of which reached statistical significance at the 0.05 level. This weaker association coincided with the progressive reduction in combination-treated cell viability at prolonged exposure, particularly at 96 h, when viability approached a lower response plateau across the multilayer construct (Fig. 1F). Under these conditions, the experimental Bliss excess values were also concentrated near zero (Fig. 2B), reducing the range of observed interaction responses. This compression of the experimental response range may have contributed to the weaker correspondence between Bliss excess and the model-derived interaction contributions across treatment times.

Overall, the SHAP interaction analysis identified DOX–PTX as the strongest pairwise interaction within the XGBoost model and demonstrated a significant positive correspondence with experimentally determined Bliss excess under concentration-varying conditions. The weaker, statistically non-significant time-dependent correspondence indicates that this relationship was not equally pronounced across all experimental settings. Together, these findings demonstrate the potential of interpretable machine learning to characterize multidimensional drug-response patterns and relate model-derived interaction effects to experimentally quantified drug interactions in the multilayer tumor model.

## Notes

### Competing Interest Statement

The authors have declared no competing interest.

